# Zero-shot design of potent and selective MC4R agonists with biased signaling and in vivo activity

**DOI:** 10.64898/2026.12.10.771778

**Authors:** Edin Muratspahić, Emina Muratspahić, Shachie Sinha, Nabarun Roy, Cunjin Su, Manisankar Ganguly, Aru Su, Navneet Singh, Seetaram Mewada, Shilpa Sarkar, Ramanuj Banerjee, Justin Decarreau, Pooja Bandawane, Buddy D. Ratner, Qingchun Tong, Arun K. Shukla, David Baker

## Abstract

De novo protein design has enabled the generation of miniproteins targeting G protein-coupled receptors (GPCRs), but designing agonists with desired pharmacological properties remains challenging and often requires screening large miniprotein libraries or optimizing initially identified binders. Here, we introduce novocortins (NVCs), a class of de novo miniprotein agonists targeting the melanocortin 4 receptor (MC4R). Using free RFdiffusion and experimentally testing only 32 designs, we identify three agonists, of which NVC4-20 and NVC4-3 are full agonists with nanomolar potencies and no detectable activity at the other melanocortin receptors tested. Both agonists robustly activate cAMP signaling and recruit β-arrestin-2, while eliciting limited ERK and RhoA activation compared with an endogenous MC4R agonist. Cryo-EM structures of both agonists bound to MC4R closely match their design models. NVC4-3 also produces a physiological response in an obese mouse model. Our results indicate that de novo protein design can yield GPCR miniprotein agonists with favorable pharmacological profiles from a limited number of experimentally tested designs.

---

GPCRs are central regulators of physiology and among the most important targets for therapeutic intervention^1^, yet designing potent and selective agonists remains challenging. Agonists must engage a receptor in a way that stabilizes an active conformation and promotes downstream signaling while distinguishing it from closely related receptors to achieve selectivity. The melanocortin receptor (MCR) family, comprising five receptors involved in energy homeostasis, pigmentation, adrenal function, and immune regulation, exemplifies this challenge^2^. These receptors share highly conserved ligand-recognition features and respond to related endogenous peptides containing a common pharmacophore (**Fig. 1A**). Designing selective agonists therefore requires interactions that distinguish among receptor subtypes while preserving those needed to drive the rearrangements of receptor microswitches and transmembrane helices associated with activation^3^.

**Fig. 1.**
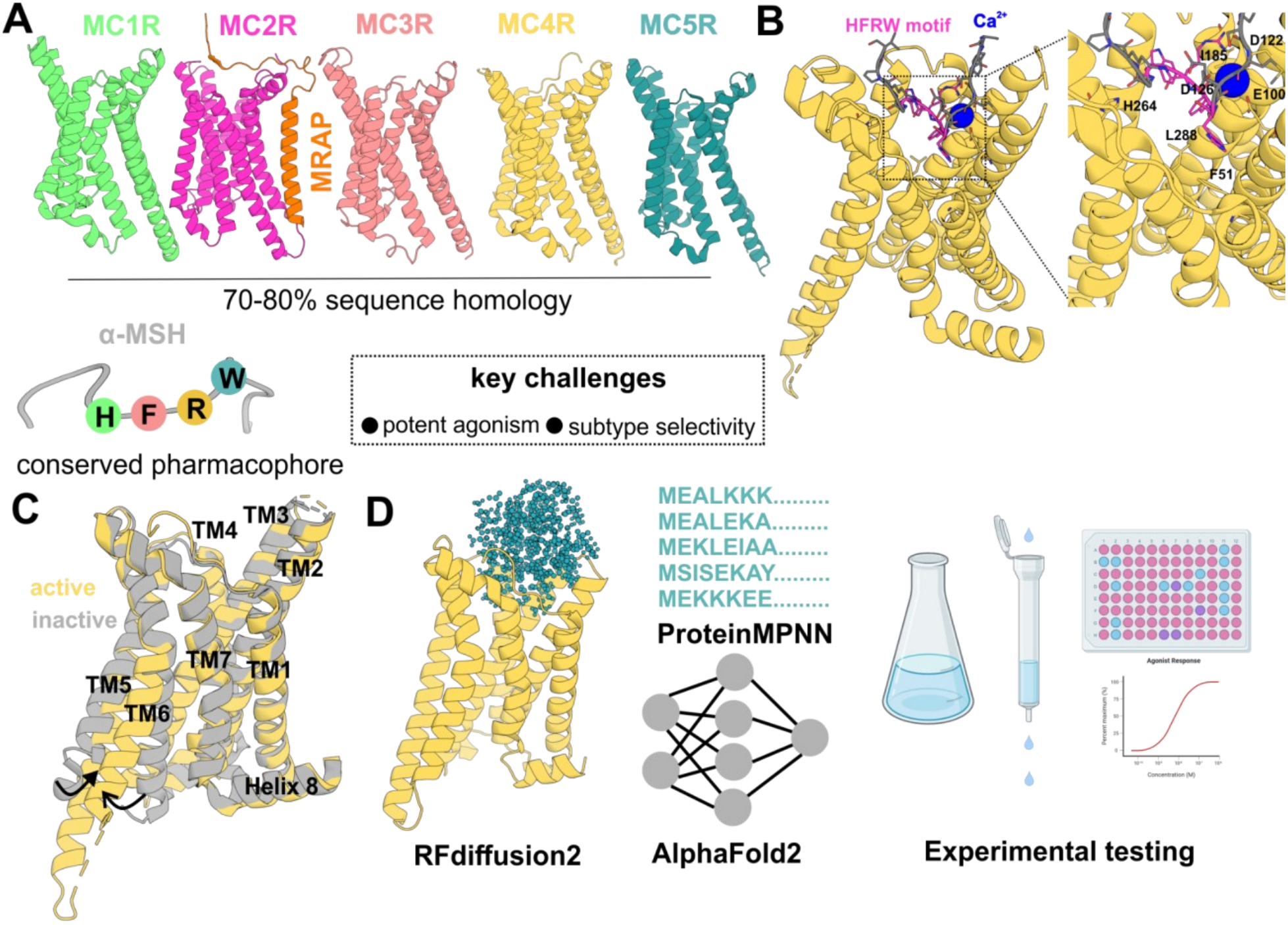
Challenges and strategy for de novo design of potent and selective MC4R agonists. **(A)** The five melanocortin receptors (MC1R-MC5R) share high sequence conservation, while their endogenous peptide agonists, such as α-MSH, contain a conserved HFRW pharmacophore, together presenting challenges for achieving selective receptor agonism. MC2R is a notable exception, requiring the accessory protein MRAP2 for functional expression and being activated by adrenocorticotropic hormone. **(B)** Structure of active state MC4R (PDB 7F53) showing the orthosteric binding pocket and key structural features required for endogenous α-MSH agonism, including the HFRW motif and a coordinated Ca²⁺ ion. **(C)** Conformational changes associated with GPCR activation, illustrating coordinated inward and outward movements of transmembrane helices and rearrangements of receptor microswitches between inactive and active receptor states. Active (PDB 7PIV) and inactive (PDB 6W25) MC4R structures are shown as a representative example. (**D)** Computational and experimental workflow for de novo MC4R agonist design. Protein backbones were generated using RF diffusion, sequences were designed using ProteinMPNN, and designs were evaluated using AlphaFold2 (AF2). The 96 selected designs were synthesized, expressed and purified for direct experimental characterization in a functional assay. The diagrams in **(D)** were created in BioRender; Muratspahic, E. https://BioRender.com/guhinol (2026).

Our previous work established that de novo protein design can generate GPCR agonists, but identifying them required probing large miniprotein libraries^4^. In some cases, developing agonists with desired pharmacological properties also required iterative cycles of computational optimization and experimental screening, adding substantial time and resource demands^4^. Here, we sought to explore whether de novo protein design could generate potent, subtype selective, and functionally distinct GPCR agonists directly from an initial design campaign, with only a limited number of experimentally tested designs and without experimental activity data or prior experimentally identified hits to guide computational design.

## De novo design of MC4R miniprotein agonists

To explore our zero-shot design strategy, we focused on the MC4R which plays a central role in regulating energy homeostasis and body weight^5^. The MC4R orthosteric binding pocket is formed by residues from multiple transmembrane helices and extracellular loops and extends from the extracellular vestibule into the transmembrane bundle (**Fig. 1B**). Agonist binding induces conformational rearrangements within the receptor, including inward and outward movements of transmembrane helices that propagate toward the intracellular face to promote downstream signaling (**Fig. 1C**)^6^. Rather than reproducing the binding mode of endogenous melanocortin peptides, which require Ca^2+^ engagement for potent receptor activation^6,7^, we sought to create compact protein backbones capable of engaging the extracellular surface of MC4R.

We used active-state MC4R structures as design templates and generated miniprotein backbones using RFdiffusion2^8^, without scaffolding around a fixed motif derived from a natural agonist or designed de novo^4^. Instead, we used free diffusion to generate new protein architectures without constraining backbone generation around such an interaction motif. Sequences were designed for each backbone using ProteinMPNN, and the resulting designs were filtered using an AlphaFold2 (AF2)-multimer interaction metric. Designs that passed the initial filters underwent partial diffusion and ProteinMPNN sequence refinement, followed by more stringent AF2-multimer and Rosetta-based filtering, yielding 96 designs for experimental testing (**Fig. 1D**).

## In vitro pharmacology of MC4R miniprotein agonists

Of the 96 de novo designed miniproteins, which we termed novocortins, 32 were expressed at sufficient yields for pharmacological characterization. Testing these in a cAMP accumulation assay identified three MC4R agonists (**Fig. 2A-B, Supplementary Fig. 1A**). While NVC4-8 showed limited activity in the micromolar range (**Supplementary Fig. 1B**), NVC4-20 and NVC4-3 activated MC4R with E_max_ values of 91 ± 9% (mean ± s.e.m., n=6) and 89 ± 7% (mean ± s.e.m., n=6) and EC_50_ values of 158 ± 39 nM (mean ± s.e.m., n=6) and 5.0 ± 1.5 nM (mean ± s.e.m., n=6), respectively (**Fig. 2C**).

**Fig. 2.**
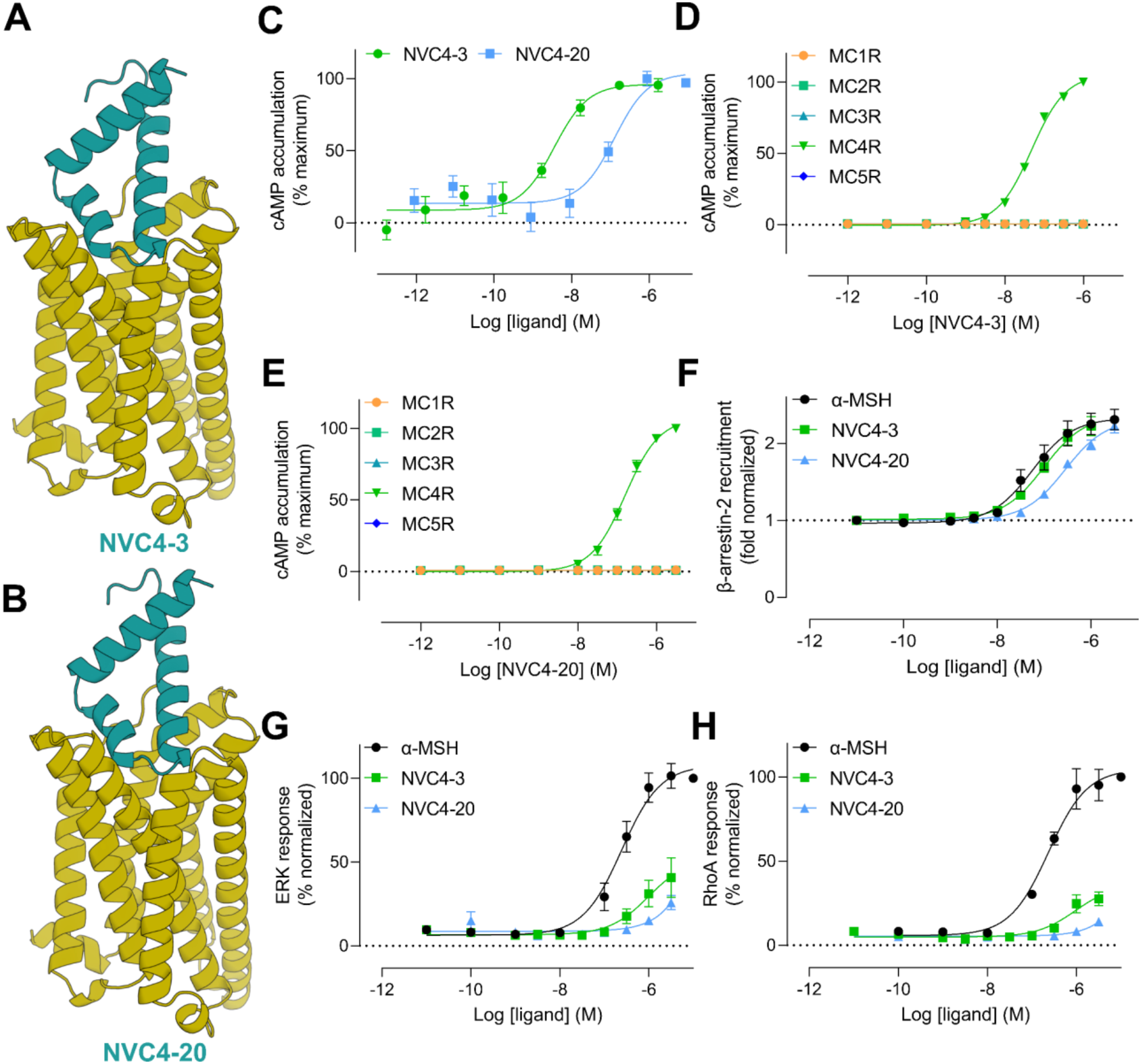
Receptor pharmacology of NVC4-3 and NVC4-20 agonists. Design models of **(A)** NVC4-3 and **(B)** NVC4-20. Miniproteins are bound to MC4R (PDB 7PIV). **(C)** cAMP assay of NVC4-3 and NVC4-20 in HEK293T cells transiently expressing MC4R. Data are shown as mean ± s.e.m. (n=6 biological replicates). Selectivity of **(D)** NVC4-3 and **(E)** NVC4-20 in a cAMP assay. α-MSH was used as positive control. Data are shown as mean ± s.e.m. (n=3 biological replicates). **(F)** β-arrestin-2 recruitment assay of NVC4-3 and NVC4-20. α-MSH was used as positive control. Data are shown as mean ± s.e.m. (n=4 biological replicates). (G) ERK and (H) RhoA activity of NVC4-3 and NVC4-20. α-MSH was used as positive control. Data are shown as mean ± s.e.m. (n=3 biological replicates).

We next assessed the subtype selectivity of these agonists across the melanocortin receptor family. Neither NVC4-20 nor NVC4-3 exhibited detectable agonistic activity at MC1R, MC2R, MC3R, or MC5R at concentrations up to 1 μM (**Fig. 2D-E**).

We then measured β-arrestin-2 recruitment, ERK activation, and RhoA activation in response to novocortins. NVC4-20 and NVC4-3 recruited β-arrestin-2 with EC_50_ values of 280 ± 20 nM (mean ± s.e.m., n = 4) and 98 ± 7 nM mean ± s.e.m., n = 4), respectively, compared with 69 ± 17 nM for the endogenous agonist α-MSH (mean ± s.e.m., n = 4) **(Fig. 2F**). Despite their nanomolar potencies for β-arrestin-2 recruitment, both novocortins activated ERK and RhoA only at micromolar concentrations. In contrast, α-MSH activated these pathways with EC_50_ values of 267 ± 65 nM and 242 ± 19 nM, respectively (mean ± s.e.m., n = 3) (**Fig. 2G-H**).

## Cryo-EM structures of novocortins bound to MC4R

We solved the cryo-EM structures of NVC4-3 and NVC4-20 bound to MC4R in complex with a mini-G_s_ protein at global resolutions of 3.16 Å and 3.17 Å, respectively (**Fig. 3A-B, Supplementary Figs. 2 and 3, Supplementary Table 1**). The receptor–binder complexes closely match the corresponding design models, with a Cα root mean square deviation (r.m.s.d.) of 0.90 Å and 0.88 Å for NVC4-3 and NVC4-20, respectively (**Fig. 3C**). Both novocortins adopt a three-helical bundle that closely matches the respective design models, with a Cα r.m.s.d. of 0.82 Å for NVC4-3 and 0.52 Å for NVC4-20 (**Fig. 3C**).

**Fig. 3.**
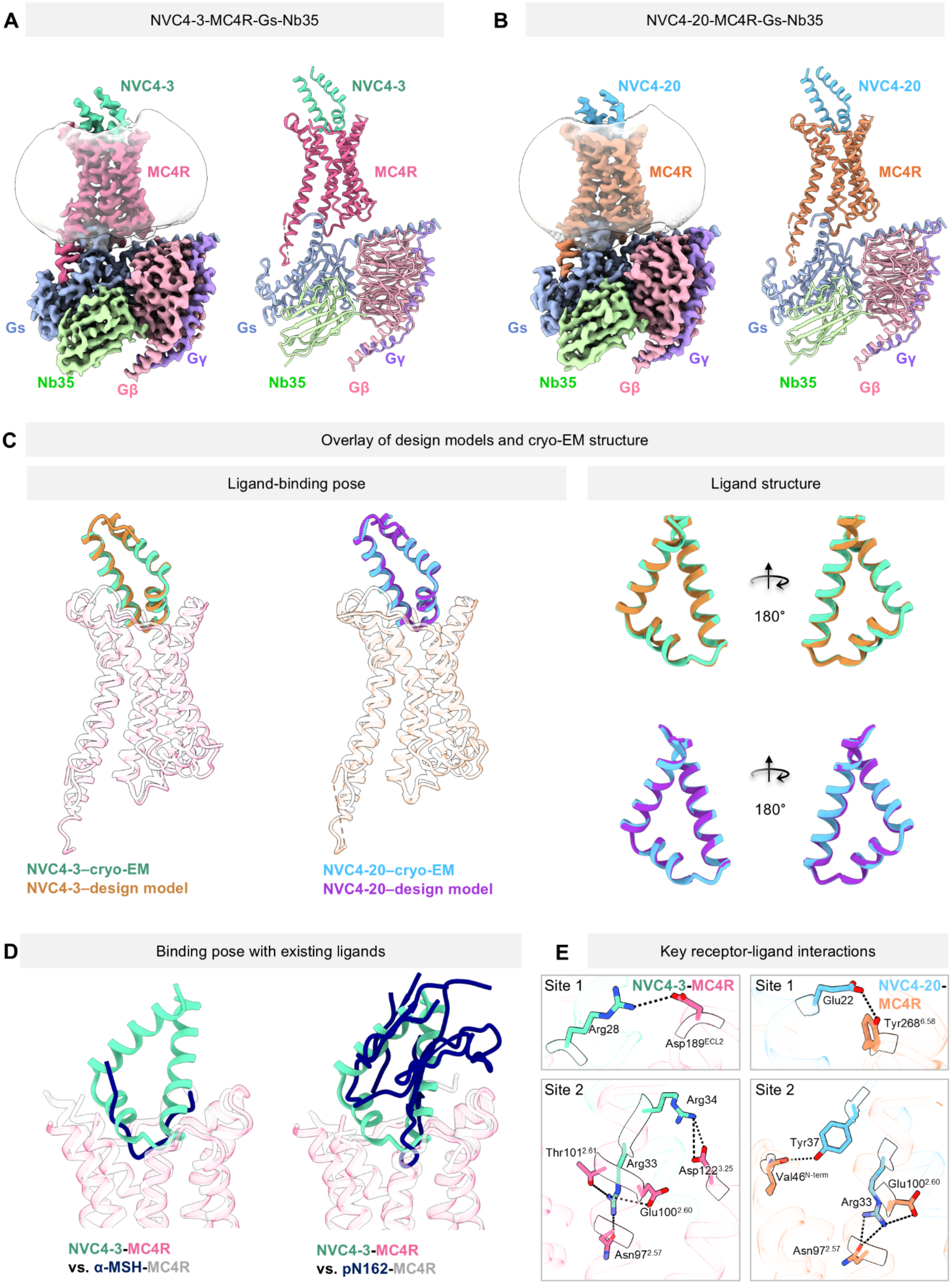
Cryo-EM structures of NVC4-3 and NVC4-20 and their comparison to binding modes of existing ligands. **(A-B)** Cryo-EM density map and fitted models of the NVC4-3-MC4R-Gs-Nb35 and NVC4-20-MC4R-Gs-Nb35 complexes. **(C)** Overlay of the design models and cryo-EM structures of NVC4-3- and NVC4-20-bound MC4R (left) and the individual ligands (right). **(D)** Comparison of the binding pose of de novo designed miniproteins against the existing α-MSH-MC4R (PDB: 7F53) and nanobody pN162-MC4R (PDB:8QJ2) structures. **(E)** Key hydrogen bonded or salt-bridge ligand-receptor interactions for NVC4-3- and NVC4-20-bound MC4R complexes.

The novocortins occupy the MC4R orthosteric binding pocket, similar to the endogenous agonist α-MSH (PDB 7F53)^6^ and a previously characterized nanobody agonist pN162 (PDB 8QJ2)^9^, despite their distinct molecular architectures (**Fig. 1D**). Both form extensive interfaces spanning the receptor N-terminus, transmembrane (TM) helices 1-4, 6, and 7, and extracellular loops ECL2 and ECL3 (**Fig. 1E**, **Supplementary Fig. 4**, **Supplementary Table 2**). Although both novocortins comprise three helices (α1–α3), receptor contacts are primarily mediated by α1 and α2, while α3 supports the overall scaffold. Two prominent interaction sites characterize each interface. In NVC4-3, Arg28 in the α1–α2 loop forms a salt bridge with MC4R Asp189^ECL2^, while Arg33 and Arg34 in α2 form polar and electrostatic contacts with Asn97^2.57^, Glu100^2.60^, Thr101^2.61^, and Asp122^3.25^. In NVC4-20, Glu22 in α1 forms a hydrogen bond with the hydroxyl group of Tyr268^6.58^, while Arg33 and Tyr37 in α2 interact with Asn97^2.57^, Glu100^2.60^, and a backbone carbonyl oxygen of the N-terminal residue Val46. Additional noncovalent contacts, including van der Waals interactions, help position both novocortins within the orthosteric pocket (**Supplementary Fig. 4**).

## In vivo efficacy of NVC4-3

We next examined the in vivo activity of NVC4-3. We used two distinct obesity models: diet-induced obesity (DIO), a commonly used model of obesity associated with diet-induced metabolic dysfunction, and a previously established melanocortin-deficiency model of obesity, in which POMC neurons are chronically inhibited by viral expression of a mutant Kir2.1 channel^10^. To allow a sufficient treatment window, treatment was initiated when body weight in both models approached 50 g. We first tested NVC4-3 in DIO mice. Intracerebroventricular (i.c.v.) administration once every other day produced no detectable changes in body weight or food intake (**Fig. 4A, B**). The absence of a body-weight response was not attributable to a failure of central delivery, as NVC4-3 administration increased c-Fos expression in the paraventricular hypothalamus (PVH) (**Fig. 4C**), a region known to mediate the effects of MC4R signaling on body-weight regulation^11^.

**Fig. 4.**
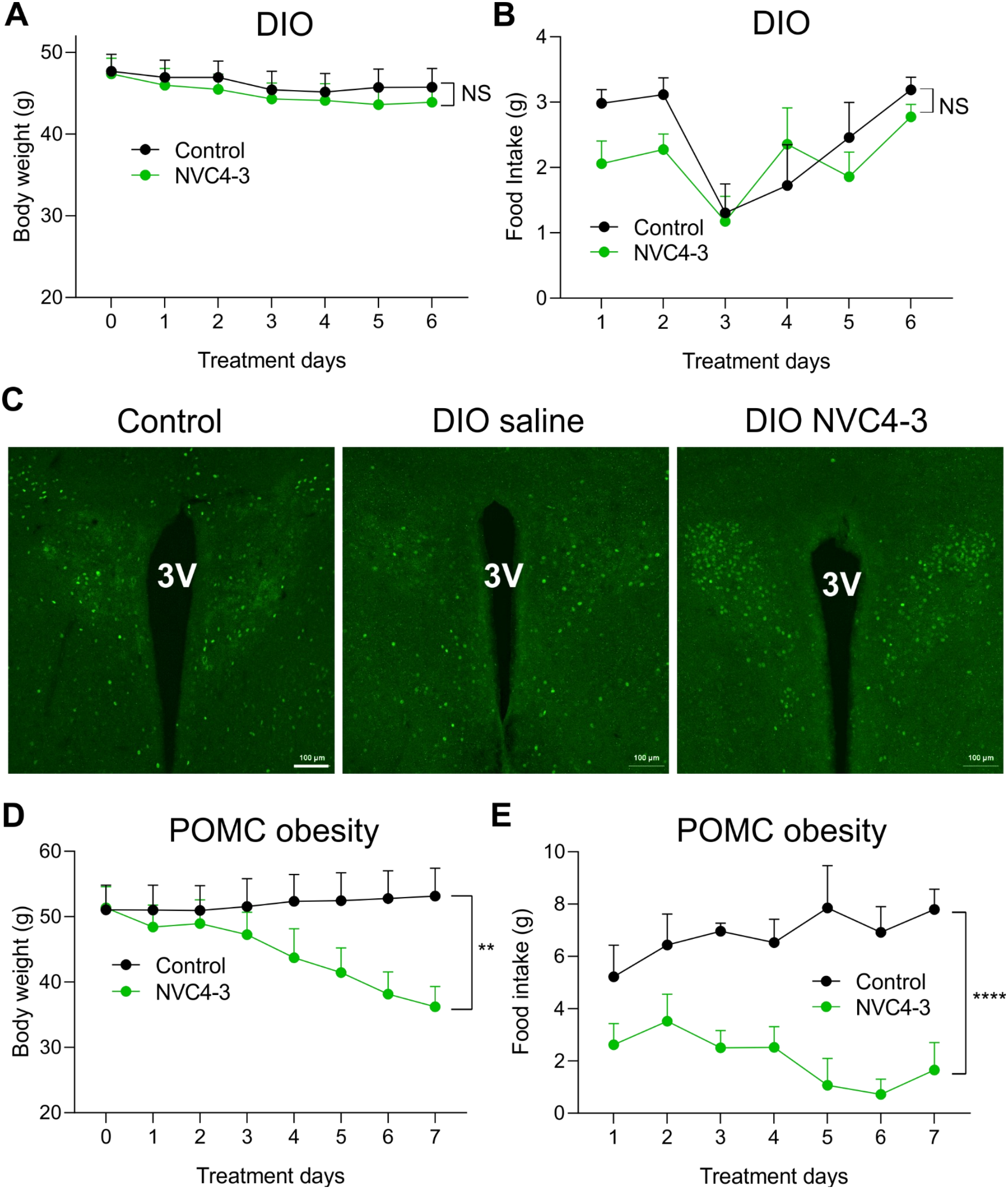
In vivo pharmacology of NVC4-3 in obese mice. **(A)** Body weight and **(B)** food intake in diet-induced obese (DIO) mice following intracerebroventricular (i.c.v.) administration of 1.2 mg/kg of NVC4-3 or saline (control) once every other day. NVC4-3 produced no detectable changes in body weight or food intake.Statistical analysis was performed using two-sided two-way ANOVA; NS, not significant. Data are mean ± s.e.m (n=6 mice per treatment day per group). (**C)** c-Fos expression in the paraventricular hypothalamus (PVH) following i.c.v. administration of NVC4-3, demonstrating central engagement of MC4R-responsive circuitry in DIO mice. 3V: third ventricle. (**D)** Body weight and **(E)** food intake in POMC-Kir2.1 mice following the same i.c.v. dosing regimen. NVC4-3 produced a rapid reduction in body weight, with more than 10 g of weight loss within 7 days, accompanied by reduced food intake. Statistical analysis was performed using two-sided two-way ANOVA. Asterisks (control versus NVC4-3) indicate statistical significance; *\*\*P* ≤ 0.01, *\*\*\*\*P* ≤ 0.0001. Data are presented as mean ± s.e.m. (n=3 mice per control group on each treatment day; for the NVC4-3 group, n=5 mice on days 0-3, n=4 on days 4-5, and n=3 on days 6-7). POMC: proopiomelanocortin.

We then measured NVC4-3 activity in POMC-Kir2.1 mice. Under the same i.c.v. dosing regimen, NVC4-3 caused a rapid reduction in body weight, with more than 10 g of weight loss within 7 days, whereas saline-treated mice continued to gain weight (**Fig. 4D**). The reduction in body weight was accompanied by reduced food intake (**Fig. 4E**).

## Discussion

We demonstrate that de novo protein design can yield potent and selective GPCR agonists with biased signaling profiles and in vivo activity through experimental testing of only a small number of designs. The strong subtype selectivity of the novocortins, despite the conserved architecture of the melanocortin receptors, shows that designed protein interactions can discriminate among closely related GPCRs. Both agonists also exhibit a biased signaling profile, combining potent β-arrestin-2 recruitment with minimal ERK and RhoA activation compared with endogenous and synthetic peptide agonists^12^.The cryo-EM structures provide a structural basis for understanding how sequence differences between novocortins sharing the same backbone influence receptor engagement and contribute to their differing potencies in cAMP signaling and β-arrestin-2 recruitment. Although our cryo-EM comparisons reveal differences in receptor engagement relative to peptide agonists and a nanobody, how these differences contribute to the distinct signaling profiles of the novocortins remains to be determined. The in vivo activity of NVC4-3 extends these findings beyond cell-based receptor activation. In the POMC-Kir2.1 obese mouse model, NVC4-3 markedly reduces body weight and food intake, potentially reflecting increased sensitivity to MC4R activation under conditions of reduced endogenous melanocortin signaling following POMC inhibition^10^. In the DIO model, however, NVC4-3 produces central target engagement without altering body weight or food intake. This result is consistent with previous studies showing that activation of MC4R neurons or overexpression of MC4R in the PVH does not alter body weight in DIO mice^10^. These contrasting responses highlight the importance of biological context in translating receptor engagement into physiological effects.

More broadly, these findings highlight the potential of de novo protein design to expand the pharmacological diversity of GPCR agonists while limiting experimental screening. Continued advances may make agonists with desired potency, selectivity, and signaling properties increasingly accessible across diverse GPCR targets.

## Methods

### Binder design using free RFdiffusion2

A total of 20,000 miniprotein backbones ranging from 45 to 85 residues in length were generated by selecting one or two hotspots within the orthosteric binding pocket of active-state MC4R structures (PDB IDs: 7PIV and 7PIU). ProteinMPNN was used to generate 10 sequences per backbone, yielding 200,000 designs. Designs were filtered using AF2-multimer metrics with the following cutoffs: min_pae_interaction < 1.5, binder_rmsd < 4, and interface_rmsd < 4. The 173 unique designs that passed these filters were subjected to partial diffusion, generating 25,000 backbones. ProteinMPNN was then used to generate 10 sequences per backbone, yielding 250,000 designs. These designs were filtered using more stringent AF2-multimer cutoffs (min_pae_interaction < 1.1, binder_rmsd < 2, and interface_rmsd < 2) and Rosetta cutoffs (ddG < −45 and sap_score < 45).

### Cloning, expression and purification of protein binders

Miniprotein designs were obtained as synthetic genes (eBlocks, Integrated DNA Technologies) with BsaI overhangs compatible with the target cloning vector, LM0627, for Golden Gate assembly. Subcloning into LM0627 yielded MSG-[miniprotein]-GSGSHHWGSTHHHHHH, containing a C-terminal SNAC cleavage tag and a 6×His affinity tag. Golden Gate assembly reactions were performed in 96-well PCR plates at a reaction volume of 5 µl. 1 µl of each reaction mixture was transformed into chemically competent BL21(DE3) cells, and 20 µl of each transformation mixture was transferred into each of four 96-deep-well plates containing 980 µl of autoinduction medium per well. The medium consisted of autoclaved TB-II supplemented with kanamycin, 2 mM MgSO₄, and 1× 5052 medium. Following incubation at 37°C for 20-24 h, cells were harvested and lysed. Clarified lysates were applied to a 75-µl bed of Ni-NTA agarose resin in a 96-well fritted plate pre-equilibrated with Tris wash buffer. The resin was washed, and proteins were eluted in 200 µl of Tris elution buffer containing 300 mM imidazole. Proteins were further purified by size-exclusion chromatography (SEC) using an ÄKTA FPLC system equipped with an ALIAS autosampler accommodating two 96-well source plates and a Superdex 75 Increase 5/150 GL column (Cytiva, 29148722). Binder hits were also expressed in 50 ml of autoinduction medium prepared as described above. Purification was performed as described for the smaller-scale cultures, using a Superdex 75 Increase 10/300 GL column (Cytiva, 29148721) for SEC.

### Cell culture

Cell lines were not tested for mycoplasma contamination or authenticated, but were routinely monitored for normal morphology, growth characteristics and contamination. HEK293T cells were grown at 37 °C (5% CO_2_ atmosphere) and cultured in Dulbecco’s modified Eagle’s medium (DMEM) supplemented with 10% fetal bovine serum and 50–100 U/ml penicillin and 100 U/ml streptomycin. Lentivirus was produced in lentiX 293T cells transfected with pMD2.G and psPAX envelope and packaging plasmids, respectively, and an MC4R transfer plasmid in a 0.22:0.33:0.44 ratio. Transduction was carried out in the presence of 0.8 µg/mL Polybrene (Santa Cruz Biotechnology, 28728-55-4) for 48 hours prior to selection with 1 μg/ml puromycin. Stable cells were maintained with puromycin selection throughout culture. Transient cell transfection was performed with the jetPRIME transfection reagent as per the manufacturer’s protocol using 10 μg of human MC4R plasmid DNA (addgene plasmid #233630; http://n2t.net/addgene:233630; RRID:Addgene_233630).

### cAMP assay

cAMP assays were performed using HEK293T cells transiently or stably expressing human MC4R, as previously described^13^. Designs were tested for cAMP accumulation in a 384-well format in technical triplicate according to the Revvity protocol. Briefly, 10 µl of cell suspension containing 3,000 cells was added to each well and incubated with 10 µl of each design prepared at twice the final concentration in 1x stimulation buffer. Following incubation at 37°C for 30 min, 10 µl each of d2-labeled cAMP and cryptate-labeled antibody was added, and the mixture was incubated for at least 1 h at room temperature. cAMP levels were quantified using homogeneous time-resolved fluorescence resonance energy transfer on a Neo2 plate reader (Agilent), with the fluorescence emission ratio at 665/620 nm as the readout. Concentration-response curves were normalized to the maximal response of NDP-α-MSH (set to 100%) and fitted to three-parameter nonlinear regression curves in GraphPad Prism (v.8).

Agonist-induced G_αs_-mediated intracellular cAMP accumulation was also measured using GloSensor assay, as previously described^14^. For selectivity studies, HEK293T cells were transfected with 3.5 μg of F22 plasmid (Promega, E2301) and 3.5 μg of pcDNA3.1 encoding the indicated N-terminally FLAG-tagged receptor. Transfections were performed using polyethyleneimine (PEI; MedChemExpress, HY-W250110E) at a DNA:PEI ratio of 1:4. At 14-16 h post-transfection, cells were washed with 1x PBS, harvested by trypsinization, and resuspended in assay buffer containing 20 mM HEPES (pH 7.4), 1x HBSS, and 0.5 mg/ml D-luciferin (GoldBio, LUCNA-5G). Cells were seeded into 96-well plates at a density of 200,000 cells per well. Plates were incubated at 37°C for 90 min, followed by a further 30 min at room temperature. Baseline luminescence was measured for three cycles using a FLUOstar Omega plate reader (BMG Labtech). Ligands were then added at the indicated concentrations, and luminescence was recorded for 11 cycles. Luminescence values measured 10 min after stimulation were used for analysis. Data were normalized to the response at the lowest concentration of each ligand, which was set to 1. Concentration-response curves were fitted using nonlinear regression in GraphPad Prism (v.11.1).

### NanoBiT-based β-arrestin recruitment assay

Agonist-induced β-arrestin-2 recruitment following receptor activation was assessed using a NanoBiT-based assay, as previously described^15,16^. Briefly, HEK293T cells were transfected with 3.5 µg of C-terminally SmBiT-tagged MC4R and 3.5 µg of N-terminally LgBiT-tagged β-arrestin-2. 16-18 h post-transfection, cells were harvested and resuspended in assay buffer containing 5 mM HEPES, pH 7.4, 1x HBSS, 0.01% BSA and 10 µM coelenterazine (GoldBio, CZ50). Cells were seeded into 96-well plates at a density of 100,000 cells per well. Plates were incubated at 37°C for 90 min, followed by an additional 30 min at room temperature. Baseline luminescence was recorded for three cycles using a FLUOstar Omega plate reader (BMG Labtech). Cells were then stimulated with the indicated ligand concentrations, and luminescence was recorded for 11 cycles. Responses were averaged across cycles 5-10, corrected for baseline luminescence, and normalized to the response at the lowest ligand concentration, which was set to 1. Concentration–response curves were generated using GraphPad Prism (v.11.1).

### ERK and RhoA reporter assay

The ERK response was measured as previously described^17^. HEK293T cells were transfected with 3.5 μg of N-terminally FLAG-tagged MC4R (pcDNA3.1) and 3.5 μg of a serum response element (SRE)-based luciferase reporter plasmid pGL4.33 (Promega, E1340). At 14-16 h post-transfection, cells were washed with 1x PBS, trypsinized and seeded into 96-well plates at a density of 100,000 cells per well in FBS-supplemented DMEM. Cells were allowed to adhere for 8 h, after which the medium was replaced with serum-free DMEM for a 12 h starvation period, to minimize basal signaling. Cells were then stimulated with the indicated ligand concentrations prepared in serum-free DMEM, and incubated at 37°C for 6 h. Before measurement, the serum-free medium was carefully replaced with assay buffer containing 20 mM HEPES, pH 7.4, 1x HBSS, 0.5 mg/mL D-luciferin (GoldBio, LUCNA-5G). Luminescence was recorded immediately for a single cycle using a FLUOStar Omega plate reader (BMG Labtech). Responses were percent normalized to the response obtained at the highest concentration of α-MSH, which was set to 100. Concentration–response curves were generated using GraphPad Prism (v.11.1).

For RhoA signaling measurements, HEK293T cells were transfected with 3.5 μg of N-terminally FLAG-tagged MC4R (pcDNA3.1) and 3.5 μg of serum response factor (SRF)-based luciferase reporter plasmid pGL4.34 (Promega, E135A). Subsequent steps were performed as described for the SRE reporter assay.

### Receptor surface expression

Receptor cell-surface expression was quantified using a whole-cell surface ELISA (**Supplementary Fig. 5A-D**), as previously described¹⁷. Briefly, at 14-16 h post-transfection, cells were seeded into 24-well plates precoated with 0.01% poly-D-lysine at a density of 200,000 cells per well. After incubation at 37°C for 24 h in a humidified CO₂ incubator, the medium was aspirated, and cells were washed once with 400 µl of 1x Tris-buffered saline (TBS). Cells were fixed with 300 µl of 4% (w/v) paraformaldehyde (PFA) on ice for 20 min and washed three times with 400 µl of 1x TBS. Non-specific binding sites were blocked by incubation with 200 µl of 1% (w/v) bovine serum albumin (BSA; SRL, 83803) prepared in 1x TBS for 90 min. Cells were then incubated with 200 µl of HRP-conjugated anti-FLAG M2 antibody (1:10,000; Sigma, A8592) for an additional 90 min.

Signal was developed by adding 200 µl of tetramethylbenzidine (TMB) substrate (Thermo Fisher Scientific, 34028) to each well and incubating until sufficient color developed. The reaction was stopped by transferring 100 µl of the substrate solution to a 96-well plate containing 100 µl of 1 M H_2_SO_4_ per well. Absorbance was measured at 450 nm using a multimode plate reader (Victor *X4*, PerkinElmer). To estimate cell number in each well, residual TMB was removed by washing once with 400 µl of 1x TBS, followed by incubation with 0.2% (w/v) Janus Green B (Sigma, 201677) for 10 min. Excess stain was removed by repeated washes with Milli-Q water, and the retained stain was eluted with 800 µl of 0.5 N HCl per well. A 200 µl aliquot of the eluate was transferred to a 96-well plate, and absorbance was measured at 595 nm. The ELISA signal was normalized to cell number by dividing the absorbance at 450 nm by that at 595 nm. Receptor surface expression was then normalized to cells transfected with empty pcDNA vector (mock-transfected cells), which were set to 1, and plotted using GraphPad Prism (v.11.1).

### Purification of NVC4-20 and NVC4-3

NVC4-3 and NVC4-20 binders were cloned into the pET-29b(+) vector with a C-terminal SNAC cleavage tag and a 6xHis affinity tag. Starter cultures were inoculated with freshly transformed *E. coli* BL21 (DE3) cells in 50 ml of Terrific Broth (TB) medium supplemented with 50 μg/mL kanamycin and grown overnight at 37°C. These cultures were used to inoculate 1 L of autoinduction medium consisting of autoclaved TB supplemented with filter-sterilized 2 mM MgSO_4_, 0.05% (w/v) D-glucose, 0.2% (w/v) D-lactose monohydrate, 0.5% (w/v) glycerol, and 50 µg/ml kanamycin. Cultures were grown at 37 °C for 24 h.

Both binders were purified from harvested pellets using the same protocol as described, with buffer pH maintained at 7.4 for NVC4-3 and 8.0 for NVC4-20.Briefly, pellets were resuspended in lysis buffer containing 20 mM sodium phosphate, 500 mM NaCl, 30 mM imidazole, 1 mM PMSF, and 2 mM benzamidine. Cells were lysed by ultrasonication, and cell debris was removed by centrifugation at 48,000 x g. Binders were captured from the clarified lysates on Ni-affinity resin (Takara, 635662) using gravity-flow columns. The resin was thoroughly washed with buffer containing 20 mM sodium phosphate, 500 mM NaCl, and 30 mM imidazole. Binders were then eluted with buffer containing 20 mM sodium phosphate and 300–500 mM imidazole. Eluted proteins were further purified by cation-exchange chromatography using a Resource S column (Cytiva, 17118001), followed by buffer exchange using PD-10 desalting columns (Cytiva, 17085101). Proteins were stored at -80 °C in 10% glycerol until further use.

### Receptor purification

MC4R, initially cloned in pcDNA3.1 with an N-terminal FLAG tag, was subsequently subcloned into pVL1393 and purified according to a previously described protocol^18^. Briefly, Sf9 cells infected with MC4R-expressing baculovirus were harvested 72 h post-infection. These pellets were homogenized using a dounce homogenizer in hypotonic buffer containing 20 mM HEPES, pH 7.4, 10 mM MgCl_2_, 20 mM KCl, 1 mM phenylmethanesulfonyl fluoride (PMSF; SRL, 84375) and 2 mM benzamidine hydrochloride (SRL, 93014-0248255), followed by centrifugation at 48,000 x g for 20 min using an A27-8 x 50 rotor (Thermo Scientific). The resulting pellets were further homogenized in hypertonic buffer containing (20 mM HEPES, pH 7.4, 1 M NaCl, 10 mM MgCl_2_, 20 mM KCl, 1 mM PMSF and 2 mM benzamidine hydrochloride), followed by centrifugation at 48,000 x g for 20 min.

For membrane solubilization, pellets were homogenized in buffer containing 20 mM HEPES, pH 7.4, 450 mM NaCl, 0.5% L-MNG (Anatrace, NG310), 0.1% CHS (Sigma-Aldrich, C6512), 1 mM PMSF and 2 mM benzamidine hydrochloride. Following the addition of 100 nM binder and 2 mM iodoacetamide, the suspension was mixed by tumbling for 2 h at 4°C. The mixture was then diluted three-fold with dilution buffer containing 20 mM HEPES (pH 7.4), 1 mM PMSF, 2 mM benzamidine hydrochloride, and 2.5 mM CaCl₂ and centrifuged at 48,000 x g for 20 min. The supernatant was filtered through 0.45 µm pore-size bottle-top filters (Merck Millipore, HVLP04700) and loaded onto pre-equilibrated gravity-flow columns containing M1 anti-FLAG resin prepared in-house.

Non-specifically bound proteins were removed by three washes with low-salt buffer containing 20 mM HEPES (pH 7.4), 150 mM NaCl, 2 mM CaCl_2_, 0.01% L-MNG and 0.01% CHS, alternating with high-salt buffer containing 20 mM HEPES, pH 7.4, 2 mM CaCl_2_, 350 mM NaCl and 0.01% L-MNG. Both wash buffers contained 100 nM binder. Bound receptor was eluted with buffer containing 20 mM HEPES (pH 7.4), 150 mM NaCl, 0.01% L-MNG, 2 mM EDTA, 250 µg/ml FLAG peptide, and 1 µM binder. Following elution, free cysteine residues in the receptor were blocked with 2 mM iodoacetamide, and excess iodoacetamide was quenched with 2 mM L-cysteine.

### Mini G-protein G_s_ purification

The construct for G_s_ was engineered as described previously^19^ and cloned into the pET15b vector with a 6xHis tag and a TEV cleavage site at the N-terminus. Freshly transformed *E. coli* BL21(DE3) cells were inoculated into 50 mL of 2xYT medium with ampicillin (100 μg/mL) and allowed to grow at 37 °C with constant shaking. The primary culture was subcultured into 1.5 L of 2xYT medium supplemented with 100 μg/mL ampicillin and allowed to grow at 37 °C. The culture was induced with 50 μM IPTG and shifted to 18 °C for overnight protein expression. The cell pellet was resuspended in a lysis buffer (40 mM HEPES, pH 7.4, 100 mM NaCl, 10% glycerol, 10 mM imidazole, 100 μM DTT, 50 μM GDP, and 1 mg/ml lysozyme) and lysed by sonication. Cell debris was pelleted by high-speed centrifugation at 43,200xg at 4 °C, and the clear supernatant was loaded onto a pre-equilibrated Ni-NTA column. Non-specific proteins were removed by extensive washing with wash buffer (40 mM HEPES, pH 7.4, 100 mM NaCl, 1 mM MgCl_2_, 10% glycerol, 40 mM imidazole, 50 μM GDP), and the bound mini-Gs was eluted with the same buffer containing 500 mM imidazole. The purified protein was then treated with TEV protease, prepared in-house at a 1:20 (w/w) TEV:mini-Gs ratio overnight during dialysis against cleavage buffer (40 mM HEPES, pH 7.4, 100 mM NaCl, 1 mM MgCl_2_, 10% glycerol and 50 μM GDP). The cleaved protein was further separated from the uncleaved population with size-exclusion chromatography on a HiLoad Superdex 200 pg column (Cytiva, 90100273) equilibrated with 40 mM HEPES, pH 7.4, 100 mM NaCl, 1 mM MgCl_2_, 10% glycerol, and 50 μM GDP. The protein was analyzed by SDS-PAGE, the fractions containing the cleaved protein were pooled, 10% glycerol supplemented and the protein was flash frozen and stored in -80 °C till further use.

### Gβ1γ2 dimer purification

N-terminal 6x His-tagged Gβ1 subunit and untagged Gγ2 subunits were cloned in the bicistronic pVL1392 vector and expressed in Sf9 cells using a baculovirus-based expression system, as previously described^20^. After harvesting, cells were dounce-homogenized in lysis buffer (20 mM Tris-Cl, pH 8.0, 150 mM NaCl, 1 mM MgCl_2_,10% glycerol, 1 mM PMSF, and 2 mM benzamidine hydrochloride) and supernatant was discarded after centrifugation at 48,000 x g for 20 min at 4 °C. Afterwards, the pellet was dounce-homogenized in solubilization buffer (20 mM Tris-Cl, pH 8.0, 150 mM NaCl, 5 mM β-mercaptoethanol, 1% DDM (Anatrace, D310), 10% glycerol, 1 mM PMSF, 2 mM benzamidine hydrochloride and 10 mM imidazole) and solubilized for 2 h at 4 °C with constant stirring. Cell debris was separated by centrifugation at 48,000 x g in a A27-8 x 50 Rotor (Thermo Scientific) and cell lysate was passed through a Ni-affinity resin (Takara, 635662) column using gravity flow. Non-specifically bound proteins were removed by washing the column with wash buffer (20 mM Tris-HCl, pH 8.0, 150 mM NaCl, 0.02 % DDM and 30 mM imidazole), and protein was eluted with elution buffer (20 mM Tris-Cl, pH 8.0, 150 mM NaCl, 0.01% L-MNG, 300 mM Imidazole). Eluted protein was concentrated with a 30 kDa MWCO concentrator (Cytiva, 28932361) and stored with 10% final glycerol concentration.

### Nb35 purification

Nb35 cloned in pET22b(+) was expressed in *E. coli* BL21(DE3) cells and purified using Ni-NTA affinity chromatography. Briefly, freshly transformed BL21(DE3) cells were inoculated into 50 mL TB medium containing 100 μg/mL ampicillin and grown at 37 °C overnight. The starter culture was used to inoculate 1 L of TB medium, which was grown at 37 °C until O.D600 reached 0.8–1.0, then induced with 1 mM IPTG and incubated at 18 °C for 16 h. Cells were harvested by centrifugation and resuspended in 5x lysis buffer (100 mM HEPES, pH 7.4, 100 mM NaCl, 1 mM PMSF, 2 mM benzamidine hydrochloride, and 1 mg/mL lysozyme) followed by cell disruption with ultrasonication and removal of cell debris with high-speed centrifugation. The lysate filtered with 0.45 µm pore-size bottle-top filters (Merck Millipore, HVLP04700) was loaded onto Ni-affinity resin (Takara, 635662) equilibrated with 10 mM HEPES, pH 7.4, 100 mM NaCl, and 10 mM Imidazole. The resin was washed with wash buffer (10 mM HEPES, pH 7.4, 100 mM NaCl, and 30 mM imidazole), following which, Nb35 was eluted with 20 mM HEPES, pH 7.4, 150 mM NaCl, and increasing concentrations of imidazole (100–500 mM), in fractions. Fractions containing proteins were pooled and further buffer-exchanged and cleaned by size-exclusion chromatography on a HiLoad Superdex 200 pg column (Cytiva, 90100273) equilibrated with 20 mM HEPES and 150 mM NaCl.

### Reconstitution of binder-MC4R-Gs-Nb35 complexes

Purified MC4R was mixed with 1.2x molar excess of G_s_ and G_βy,_ 1.5x molar excess of Nb35, and 3x molar excess of NVC4-3 or NVC4-20 in the presence of 25 mU/mL apyrase (NEB, Cat. no. M0398S), and complexing was allowed for 2 h at room temperature. The receptor complex was concentrated with a 100 kDa MWCO centrifugal filter device (Merck, UFC810008) and separated from the unbound component by size-exclusion chromatography on a Superose 6 Increase 10/300 GL column (Cytiva, 29091596), equilibrated with an SEC buffer (20 mM HEPES, pH 7.4, 100 mM NaCl, 0.00075% (w/v) L-MNG, 0.00025% (w/v) GDN (Anatrace, GDN101), 0.0001% CHS and 1µMNVC4-3 or NVC4-20). The SEC eluate was analyzed on 12% SDS-PAGE, and complex fractions were concentrated to ∼20 mg/ml and stored at −80 °C till grid-freezing.

### Cryo-EM sample preparation and data acquisition

3 µl of reconstituted complexes at ∼20 mg/ml and ∼17.8 mg/ml for NVC4-3-MC4R-Gs-Nb35 and NVC4-20-MC4R-Gs-Nb35 complexes respectively, were pipetted onto glow discharged Quantifoil holey Au grids (R1.2/1.3), loaded onto a Vitrobot Mark IV plunge freezer (Thermo Fisher Scientific) maintained at 4°C and 100% humidity, blotted for 5 s and flash-frozen in liquid ethane (-181°C). Cryo-EM data collection was performed on a Titan Krios G4 microscope (Thermo Fisher Scientific) operating at 300 kV, using a Gatan K3 direct electron detector (Gatan Inc.) and equipped with a BioQuantum K3 energy filter. Movie stacks were recorded automatically in counting mode with EPU software (Thermo Fisher Scientific), at a magnification of 165,000x (pixel size of 0.53 Å) for the NVC4-3-MC4R-Gs-Nb35 complex and at a magnification of 105,000x (pixel size of 0.86 Å) for the NVC4-20-MC4R-Gs-Nb35 complex. Data were collected over a defocus range of -0.8 to -1.6 µm, with a total dose of 75 e/A2 and total exposure time of 4 s.

### Cryo-EM data processing

Movies were aligned and dose weighted with the Patch Motion Correction (multi) utility in CryoSPARC Live (v.4.5.3)^21^. Further processing of motion corrected micrographs for NVC4-3-MC4R-Gs-Nb35 and NVC4-20-MC4R-Gs-Nb35 complexes were performed in CryoSPARC v.4.6.2 and v.4.0.2, respectively. CTF parameters of motion-corrected micrographs were estimated with Patch CTF (multi). Particles were automatically picked with blob picker, followed by particle extraction with an appropriate box size for subsequent 2D classification. Iterative 2D classification was performed to remove junk particles and ice contaminants. 2D class averages representing different orientations and with clear secondary structural features were selected for further processing. The particle stacks were subjected to ab-initio reconstruction followed by Heterogenous Refinement. Particles corresponding to the best 3D classes were subjected to non-uniform refinement^22^ to obtain the final refined maps, and the resolutions were determined by Gold Standard Fourier Shell Correlation (FSC) at 0.143 criterion, using half maps as input. Local resolutions of all maps were estimated with a modification of the Blocres^23^ sub-program implemented within CryoSPARC. Data collection, processing and refinement statistics are included in **Supplementary Table 2**.

### Model building and refinement

Coordinates of NVC4-3- and NVC4-20-MC4R complexes were generated with AlphaFold, while the coordinates of mini-G_s_, G_β_, G_γ_ and Nb35 were obtained from a previously solved structure (PDB:7DH5). The coordinates obtained were rigidly docked into the final EM maps following which the docked-in coordinates and maps were imported in COOT^24–26^ for subsequent rounds of flexible fitting and model building. The rebuilt models were subjected to iterative rounds of real space refinement in Phenix^27,28^ and manual adjustments in COOT to obtain models with good statistics, with most of the residues lying in the most favored region of the Ramachandran plot. All figures used in the manuscript have been prepared with UCSF ChimeraX (v.1.9 or v.1.12)^29,30^. Interface contacts were analyzed with PDBsum1^31^.

### Obesity treatment study

Two mouse models of obesity were used to test the in vivo effects of the miniprotein: diet-induced obesity (DIO) and melanocortin dysfunction-induced obesity. To induce DIO, adult wild type C67 male mice (7-8 weeks of age) were switched to a high-fat diet (HFD) and maintained on this diet for an additional 8 weeks. For melanocortin deficiency-induced obesity, we used a previously established model, in which POMC neurons are chronically inhibited by expression of a mutated form of Kir2^11^. Briefly, adult POMC-Cre male mice (male, 8–10 weeks old) were anesthetized in an induction chamber with 3% isoflurane at a flow rate of 2.0 L/min. Mice were placed in a stereotaxic frame (RWD, Shenzhen, China) on a thermal blanket and maintained under anesthesia with 1.5% isoflurane delivered at a low rate of 1.5 L/min through a gas anesthesia mask for the duration of surgery. Viral vectors were delivered using a 0.5-μl syringe (Neuros Model 7000.5 KH, point style 3, Hamilton, Reno, NV, USA) mounted on a motorized stereotaxic injector (Quintessential Stereotaxic Injector; Stoelting). AAV-EF1α-DIO-Kir2.1-P2A-dTomato (Kir2.1) (titer > ∼1 × 10¹² particles/ml) was bilaterally injected into the arcuate nucleus (150 nl/site at 30 nl/min) using the following coordinates relative to bregma: anteroposterior (AP), −1.50 mm; mediolateral (ML), ±0.25 mm; dorsoventral (DV), −5.90 mm.

For the obesity treatment study, DIO and Kir2.1 mice (the latter at 5 weeks after viral injection) were anesthetized using the protocol described above. A guide cannula (RWD, Shenzhen, China) was implanted into the lateral ventricle (AP, 0.0 mm; ML, −0.95 mm; DV, −2.5 mm) for NVC4-3 or PBS infusion. A dummy cannula was inserted into the guide cannula and screwed into place to prevent contamination. Mice were singly housed after cannula implantation. After one week of recovery, mice received 3 μl of NVC4-3 (molecular weight, 8.2 kDa; dose, 1.2 mg/kg) or PBS infused over 3 min under brief isoflurane anesthesia every other day. Body weight and food intake were recorded daily throughout the treatment period. The mouse procedures were approved by the animal welfare committee of the University of Texas Health Science Center at Houston.

### c-Fos immunostaining

Brain sections were washed three times for 5 min each in PBS containing 0.1% Triton X-100 and blocked for 1 h at room temperature in PBS containing 0.1% Triton X-100 and 5% normal donkey serum. Sections were then incubated overnight at 4 °C with rabbit anti-cFos antibody (1:1,000; Cell Signaling Technology, 2250) diluted in the blocking solution. The following day, sections were rinsed three times in PBS containing 0.1% Triton X-100 and incubated with secondary antibodies diluted in the same blocking solution. Free-floating sections were mounted onto glass slides and coverslipped with Fluoromount (Diagnostic BioSystems Inc., Sigma-Aldrich). Images were acquired using a Leica TCS SP5 confocal microscope (Leica Microsystems, Wetzlar, Germany).

### Statistical analysis

In vivo pharmacological data of NVC4-3 were analyzed using two-sided two-way ANOVA.

## Data availability

Cryo-EM maps and models have been deposited in the Electron Microscopy Data Bank (EMDB) and the Protein Data Bank (PDB) under the following accession codes: NVC4-3-MC4R-Gs, PDB: 47NN, EMDB ID: EMD-84555 and NVC4-20-MC4R-Gs, PDB: 47NO, EMDB ID: EMD-84556.

## Code availability

The Rosetta macromolecular modelling suite (https://www.rosettacommons.org) is freely available to academic and non-commercial users. Commercial licences for the suite are available through the University of Washington Technology Transfer Office. Code for using RFdiffusion2, ProteinMPNN and ProteinMPNN-FastRelax are available at GitHub: https://github.com/RosettaCommons/RFDiffusion2_all_the_code, https://github.com/dauparas/ProteinMPNN, and https://github.com/nrbennet/dl_binder_design.

### Acknowledgments

We thank L. Goldschmidt and K. VanWormer, respectively, for maintaining computational and wet laboratory resources at the Institute for Protein Design. We also thank Dr. Manish K. Yadav for helping with MC4R expression, Gokul G. Nair for helping with cellular assays, and Ravi Ranjan and Pradeep Goutam for their assistance in cryo-EM grid freezing and data collection. A.K.S. is a recipient of the Sonu Agrawal Memorial Chair from IIT Kanpur.

## Author contributions

Ed.M. conceptualized the study. Ed.M. designed binders. Ed.M., P.B., N.S. and S.M. cloned, expressed and purified binders. Ed.M., Em.M., S.Sinha and S.Sarkar pharmacologically characterized binders. Ed.M., Em.M., and N.R. drafted the manuscript. Ed.M. and Em.M. prepared Figures 1, 2, and 4. N.R., M.G., and R.B. processed the cryo-EM data, determined and analyzed the structures, and prepared Figure 3. N.S. and S.M. purified Nb35 and MC4R, and reconstituted the complexes for cryo-EM. C.S. performed in vivo studies with NVC4-3 agonist of MC4R. A.S. performed c-Fos immunostaining. J.D. generated cell line stably expressing MC4R. Ed.M., Em.M., N.R., B.D.R., Q.T., A.K.S. and D.B. reviewed and edited the work. B.D.R., Q.T., A.K.S. and D.B. provided research funding and supervision.

