## Supplementary Information for "Zero-shot design of potent and selective MC4R agonists with biased signaling and in vivo activity"

[#]These authors contributed equally.
*Correspondence: edinm2@uw.edu, qingchun.tong@uth.tmc.edu, arshukla@iitk.ac.in, dabaker@uw.edu

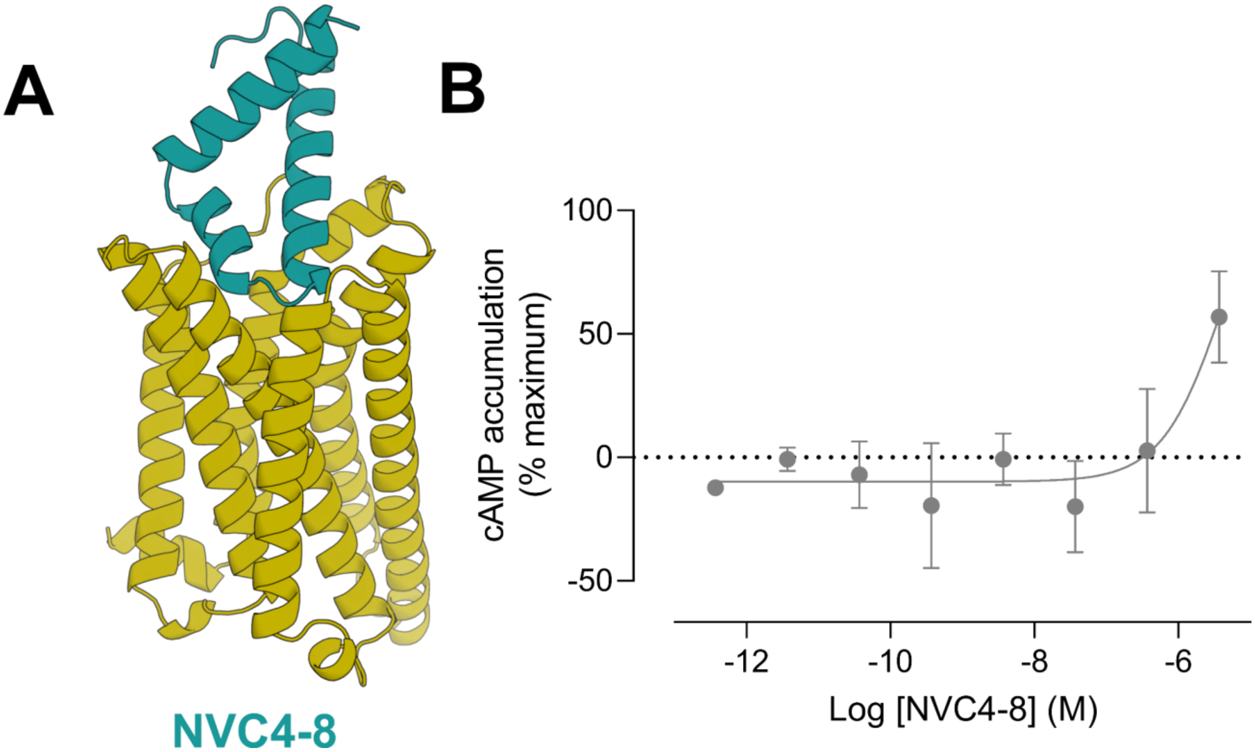


**Supplementary Fig. 1. Design model and pharmacological characterization of NVC4-8 at MC4R. (A)** Design model of NVC4-8 bound to MC4R. **(B)** Agonist activity was measured in HEK293T cells transiently expressing MC4R. Data are presented as mean ± s.d. (n=2, biological replicates).

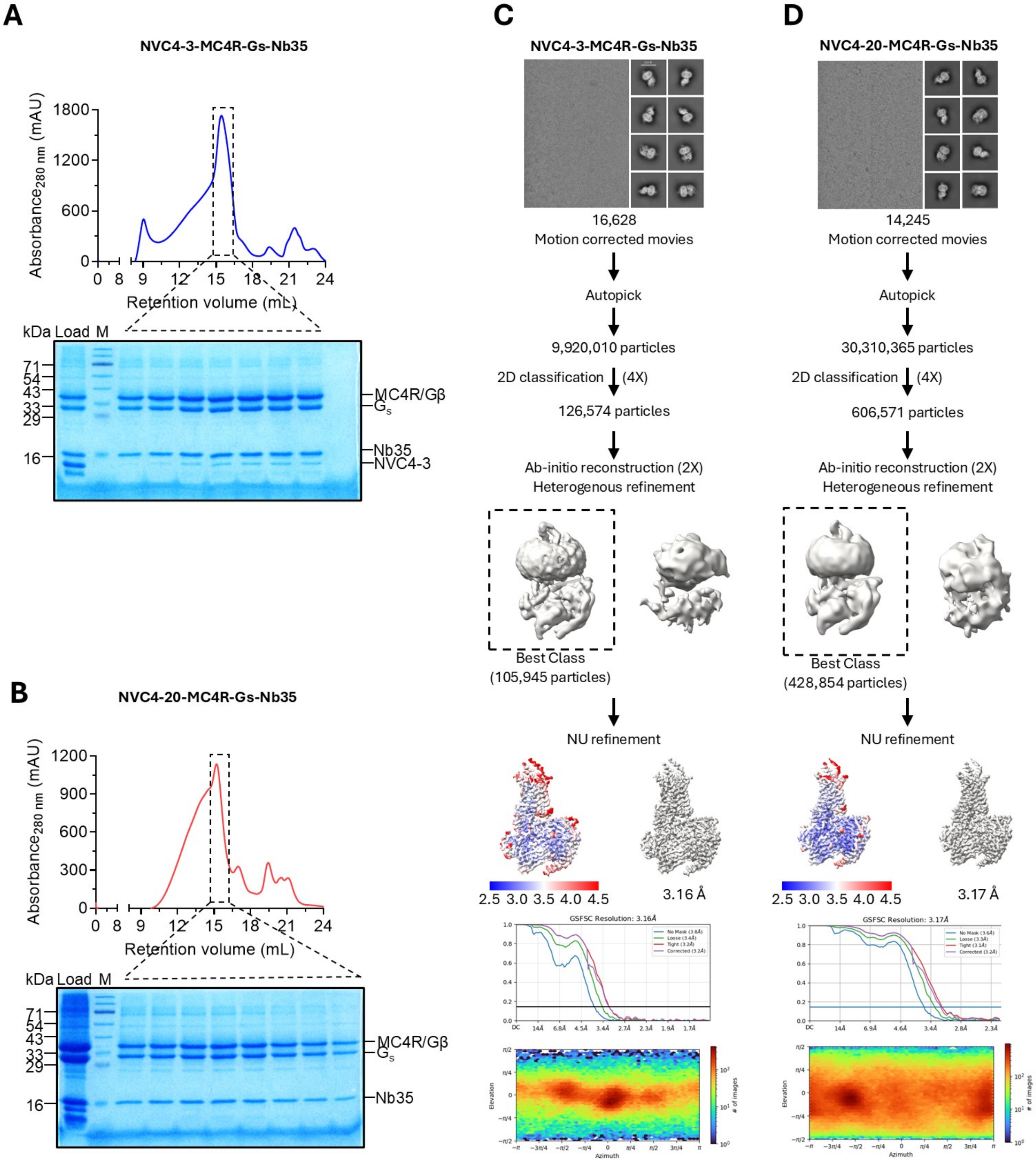



**Supplementary Fig. 2. Size-exclusion chromatograms, SDS-PAGE gels and cryo-EM data processing workflow of complexes. (A-B)** SDS-PAGE gels of NVC4-3-MC4R-Gs-Nb35 and NVC4-20-MC4R-Gs-Nb35 complexes. **(C-D)** Representative cryo-EM micrograph, selected 2D class averages representing different orientations, schematic representation of cryo-EM data processing workflow, local resolution map of the 3D reconstruction, gold standard Fourier shell correlation curve (GSFSC) at 0.143 threshold, and angular distribution of the particles against the final reconstruction of NVC4-3-MC4R-Gs-Nb35 and NVC4-20-MC4R-Gs-Nb35 complexes, respectively.

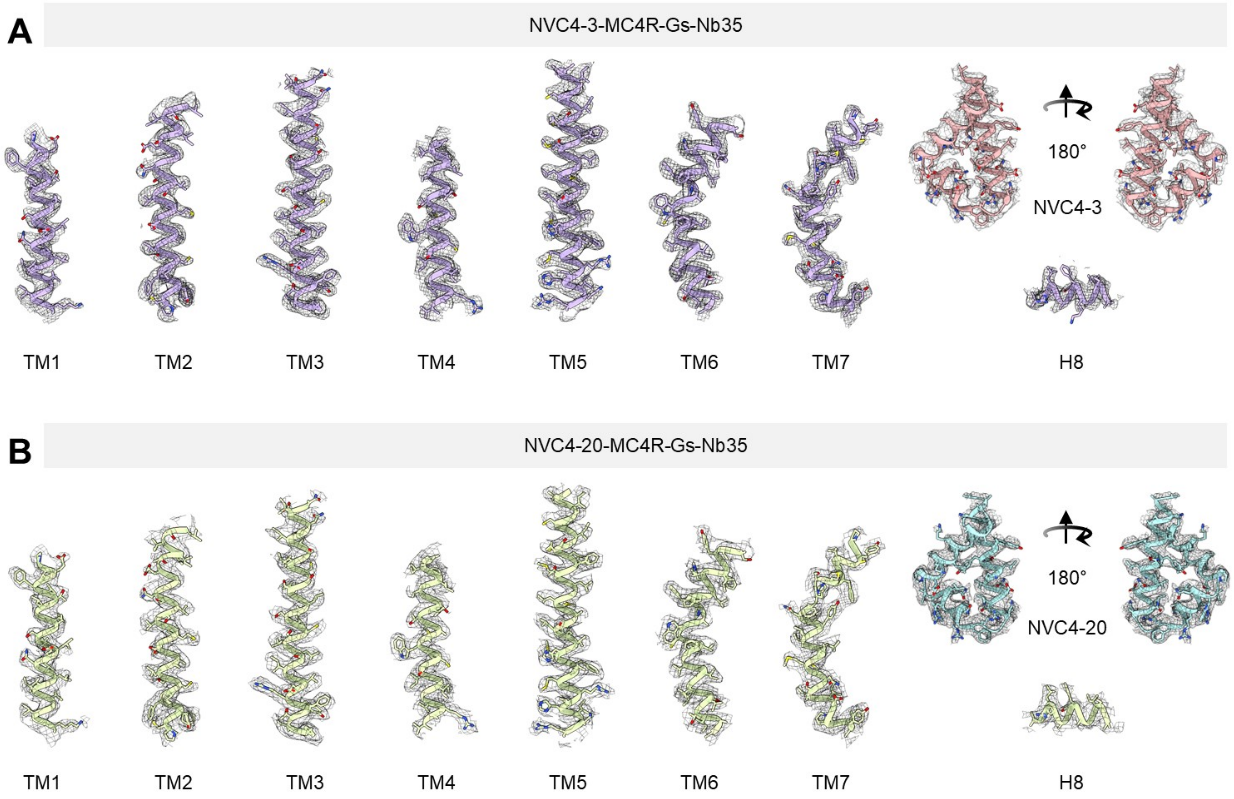


**Supplementary Fig. 3: Cryo-EM densities of transmembrane (TM) helices of MC4R binders. (A)** NVC4-3-MC4R-Gs-Nb35 complex, displayed at a contour level of 0.06 and **(B)** NVC4-20-MC4R-Gs-Nb35 complex, displayed at a contour level of 0.09.

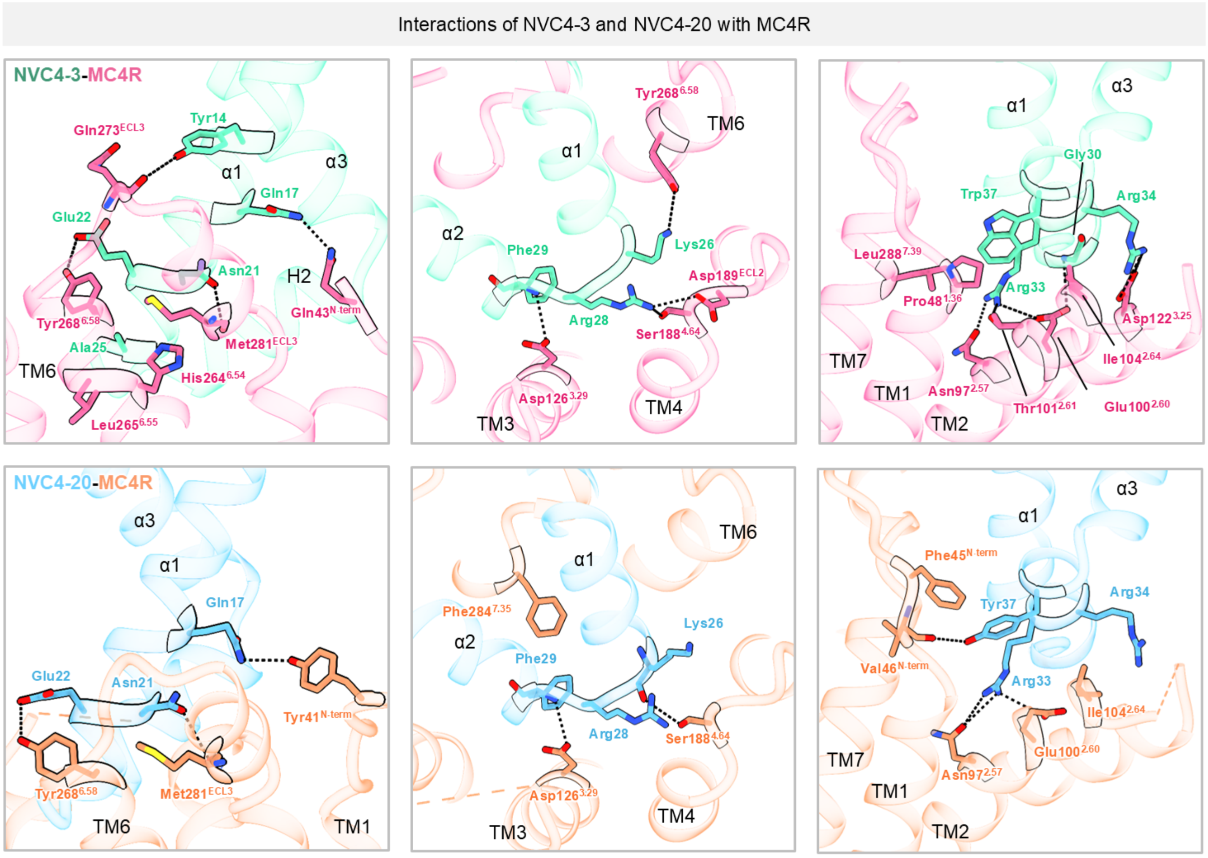


**Supplementary Fig. 4: Binder-receptor interactions.** Interactions of NVC4-3 (top) and NVC4-20 (bottom) with MC4R are shown. Both binders form extensive interactions with MC4R’s N-terminus, extracellular loops 2 and 3 (ECL2 and ECL3) and deep orthosteric binding pocket.

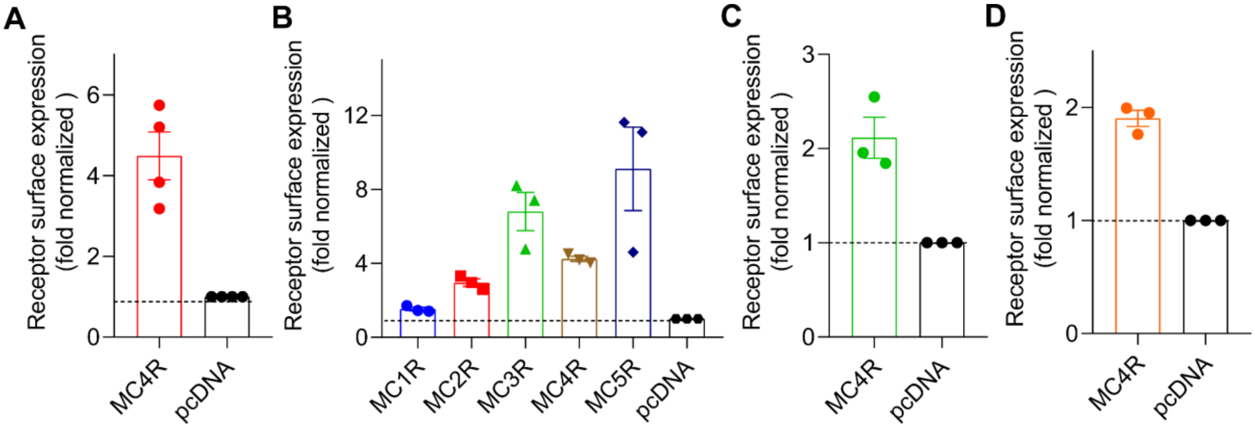


**Supplementary Fig. 5. Surface expression of MC4R and other melanocortin receptors.** A representative example of the receptor surface expression corresponding to **(A)** β-arrestin-2 recruitment assay, (B) cAMP assay for measuring selectivity, **(C)** ERK and **(D)** RhoA activation. Data was quantified and normalized relative to mock-transfected cells and is shown as mean ± s.e.m. (n=4 for **(A)** and n=3 for **(B-D)**).

**Supplementary Table 1. Cryo-EM data collection and refinement statistics.** Data collection and processing parameters for the NVC4-3- and NVC4-20-bound MC4R structures, respectively.

| | **NVC4-3-MC4R-Gs-Nb35** | **NVC4-20-MC4R-Gs-Nb35** |
| --- | --- | --- |
| | **PDB: 47NN**<br>**EMDB: EMD-84555** | **PDB: 47NO**<br>**EMDB: EMD-84556** |
| Microscope | Titan Krios | Titan Krios |
| Camera | GIF/K3 | GIF/K3 |
| Magnification | 165,000x | 105,000x |
| Voltage (kV) | 300 | 300 |
| Defocus range (µm) | -0.8 to -0.16 | -0.8 to -0.16 |
| Total dose ($e^-/A^2$) | 75 | 75 |
| Pixel size (Å) | 0.53 | 0.86 |
| Micrographs (no.) | 16,628 | 14,245 |
| Initial particles (no.) | 9,920,010 | 30,310,365 |
| Symmetry imposed | C1 | C1 |
| Final particles (no.) | 105,945 | 428,854 |
| Map resolution (Å) | 3.16 | 3.17 |
| FSC threshold | 0.143 | 0.143 |
| **Refinement** | | |
| Model resolution (Å) | 3.3 | 3.3 |
| FSC threshold | 0.5 | 0.5 |
| **Model composition** | | |
| Non-hydrogen atoms | 8007 | 8,029 |
| Protein residues | 1054 | 1,058 |
| **r.m.s. deviation** | | |
| Bond length (Å) | 0.002 | 0.003 |
| Bond angle (º) | 0.467 | 0.459 |
| **Validation** | | |
| Favored (%) | 97.2 | 97.21 |
| Allowed (%) | 2.8 | 2.79 |
| Disallowed (%) | 0 | 0 |
| MolProbity score | 1.17 | 1.14 |
| Clash Score | 2.41 | 2.22 |

**Supplementary Table 2. Binder-receptor interactions.** Hydrogen bonds and salt bridges formed between NVC4-3 and NVC4-20 with MC4R are highlighted in blue and red, respectively.

| **NVC4-3 residue** | **MC4R residue (distance (Å))** |
| --- | --- |
| Tyr14 | $Gln273^{ECL3}$ (3.86) |
| Gln17 | $Gln43^{N\text{-}term}$ (3.23) |
| Asn21 | $Met281^{ECL3}$ (3.60) |
| Glu22 | $Tyr268^{6.58}$ (3.56) |
| Ala25 | $His264^{6.54}$ (3.69), $Leu265^{6.55}$ (3.37), $Tyr268^{6.258}$ (3.67) |
| Lys26 | $Ser188^{4.64}$ (3.61), Tyr268 (3.67) |
| Gly27 | $Asp126^{3.29}$ (3.40) |
| Arg28 | $Asp126^{3.29}$ (3.62), $Ser188^{4.64}$ (3.49), $Asp189^{4.65}$ (3.55) |
| Phe29 | $Asp126^{3.29}$ (3.65) |
| Gly30 | $Glu100^{2.60}$ (3.63) |
| Arg33 | $Asn97^{2.57}$ (2.69), $Glu100^{2.60}$ (3.97), $Thr101^{2.61}$ (3.01), $Ile104^{2.64}$ (3.69), $Leu288^{7.39}$ (3.84) |
| Arg34 | $Ile104^{2.64}$ (3.76), $Asp122^{3.25}$ (3.25) |
| Trp37 | $Pro48^{N\text{-}term}$ (3.87) |
| **NVC4-20 residue** | **MC4R residue (distance (Å))** |
| Gln17 | $Tyr41^{N\text{-}term}$ (3.42) |
| Asn21 | $Met281^{ECL3}$ (3.73) |
| Glu22 | $Tyr268^{6.58}$ (2.17) |
| Ala25 | $Leu265^{6.55}$ (3.78), $Tyr268^{6.58}$ (3.52) |
| Lys26 | $Ser188^{4.64}$ (3.59) |
| Gly27 | $Asp126^{3.29}$ (3.02) |
| Arg28 | $Asp126^{3.29}$ (3.37) |
| Phe29 | $Asp126^{3.29}$ (3.49), $Phe284^{7.35}$ (3.84) |
| Arg33 | $Asn97^{2.57}$ (3.27), $Glu100^{2.60}$ (3.46) |
| Arg34 | $Ile104^{2.64}$ (3.76) |
| Tyr37 | $Phe45^{N\text{-}term}$ (3.54), $Val46^{N\text{-}term}$ (2.93) |
